# Inferring heterogeneous response dynamics from snapshot data through event-based mechanistic population mapping

**DOI:** 10.64898/2026.12.18.775218

**Authors:** Javiera Cortés-Ríos, Maria Rodriguez-Fernandez

**Author notes:** Corresponding authors: (JCR); (MRF).

## Abstract

Cells exposed to the same treatment can respond differently depending on their drug sensitivity and initial state. Single-cell snapshots capture the resulting phenotypic distributions but provide limited information about the histories that generated them. We developed an event-based mechanistic population mapping approach that combines predicted event histories with experimentally characterized reference distributions to relate individual dynamics to population measurements without explicitly modeling every measured variable. By accounting for the contributions of individual cells and their descendants, the approach infers distributions of response properties from experimental data. We applied it to MCF-10A cells treated with palbociclib or nocodazole, using a previously calibrated cell-cycle model and a phenotypic axis reconstructed from 12 markers. Joint calibration captured the main features of the 24 h distributions (Hellinger distances 0.117 and 0.100) and predicted the location of the accumulation peaks at 48 h. Under palbociclib, initial phase and sensitivity jointly shaped cell fate; 13% of starting lineages were inferred to remain cycling at 24 h, decreasing to a predicted 5% at 48 h. Under nocodazole, initial phase determined whether cells arrested before mitosis or entered mitosis, while retention duration governed the timing of exit without division. Synthetic data experiments demonstrated recovery of response distributions and the means and proportions of separated subpopulations under the assumed model. Thus, by linking mechanistically predicted events to empirical phenotypic distributions, the approach enables inference of individual response properties from snapshot data, revealing how individual variability shapes cellular fates and population dynamics.

**Author summary:** Cells exposed to the same drug can respond differently depending on their sensitivity and initial cellular state. Although single-cell snapshots capture the resulting phenotypic heterogeneity, they do not reveal how individual cells reached their observed states. We developed a population modeling approach that uses simulated cellular histories, including the timing of events such as division and arrest, to reconstruct experimentally observable distributions. By comparing predicted and measured distributions, the approach estimates the underlying variation in cellular properties. We applied the approach to human mammary epithelial cells treated with palbociclib or nocodazole. Despite inducing cell accumulation in a similar region of the measured cell-cycle axis, the two drugs gave rise to distinct inferred response histories, including arrest before or after division and mitotic exit without division. For both treatments, the model predicted the region of cell accumulation at 48 hours. The developed approach provides a way to investigate how distinct cellular histories contribute to similar phenotypes and offers a basis for adaptation to other biological systems.

## Introduction

Cells within a population rarely respond uniformly to a perturbation. Individual properties, such as drug sensitivity and cellular state at the onset of exposure, shape subsequent dynamics, so that distinct histories can lead to similar measured phenotypes. This interplay occurs across diverse biological systems, including variability in apoptosis [1], bacterial survival during antibiotic exposure [2], immune-cell progeny [3], and viral transcription [4]. Population measurements capture the combined outcome of these heterogeneous responses but provide limited information about the individual properties and histories that generated them.

A central challenge is relating individual dynamics described by mechanistic models to experimentally accessible population distributions, particularly when measured variables do not correspond directly to model variables. Mechanistic population models have been used to infer distributions of individual properties by comparing simulated molecular responses with single-cell measurements [5–9], while population dynamics and optimal transport approaches characterize the evolution of cell-state distributions and relationships between snapshots [10,11]. Structured population models relate cell age and division history to cell-cycle composition [12] or proliferation-assay fluorescence distributions [13]. These approaches have been used to quantify drug-induced changes in progression, arrest, and death [12,14,15]. Mechanistic lineage simulations also link intracellular regulation to division and death events and their consequences for population-level viability [16].

However, beyond their effects on cellular state and population composition, biological events can serve as temporal references for relating individual mechanistic trajectories to experimentally observed phenotypes. In steadily proliferating populations, ergodic analysis and age-structured models establish relationships between individual cell progression, age distributions, and molecular phenotypes measured in snapshots [17–19]. Such models can describe cells jointly by their age and the age at which they will divide [19]. Under pharmacological perturbation, however, differences in initial cellular state and drug sensitivity can alter the timing and occurrence of subsequent events, such that the time elapsed since a biological event need not reflect progression towards the next event. For example, cells of similar age since division may differ in how soon or whether they will divide again. The timing of preceding and subsequent predicted events can therefore provide complementary information about cellular progression and the phenotype of a cell at the time of measurement. Incorporating these temporal relationships into an observation model offers a means of linking heterogeneity in individual cellular properties, through its effects on cellular dynamics, to experimentally observed phenotypic distributions.

The cell cycle provides a particularly informative system for developing this approach because drug responses depend on both the stage of progression at treatment onset and the subsequent timing of cellular events. Differences in initial phase and sensitivity can lead cells exposed to the same drug to arrest at different stages, continue cycling, or escape the intended effect [20,21]. Advances in single-cell profiling [22–24] and computational reconstruction of cell-cycle progression from cross-sectional measurements [17,25–27] have enabled the characterization of phenotypic changes throughout the cycle. In parallel, mechanistic models have established relationships between molecular regulation and cell-cycle progression and arrest [28–31], with data-driven models providing quantitative descriptions of the underlying molecular dynamics [32–34]. Average trajectories reconstructed from multiplexed single-cell data have also been used to calibrate mechanistic models of proliferation and drug-induced arrest [33,34]. While these calibrations describe the average population response, extending their use to investigate response heterogeneity requires a means of relating the range of individual trajectories generated by the mechanistic model to the distributions captured by single-cell measurements.

Here, we introduce an event-based mechanistic population mapping approach that uses the timing of biological events to relate individual cellular dynamics to experimentally observed phenotypic distributions. Starting from a mechanistic model, we simulate how differences in initial cellular states and drug-response properties give rise to distinct trajectories and event histories. The approach integrates these histories with experimentally characterized reference distributions to construct an observation model in which the timing of preceding and subsequent predicted events determines how individual cells are represented in the measured phenotypic space. By incorporating this mapping into a population-level inference approach that accounts for the relative frequency of each history and its contribution to population growth, we predict population distributions and, through comparison with experimental measurements, infer the cellular properties underlying heterogeneous drug responses. This formulation separates mechanistic dynamics from their experimental representation, facilitating its adaptation to other biological systems and types of measurements. We illustrate the approach using a previously calibrated ordinary differential equation (ODE) model of the cell cycle [34] to investigate responses to palbociclib and nocodazole, two drugs that perturb different stages of the cycle yet induce cell accumulation in a similar region of a reconstructed cell-cycle axis. By jointly calibrating the population model against the 24 h distributions, we inferred distributions of drug sensitivity for palbociclib and mitotic retention times for nocodazole and used these estimates to predict population distributions at 48 h. Through this application, we examine how population measurements can inform the inference of individual response properties and reveal the distinct cellular histories underlying heterogeneous drug responses.

## Results

### Linking simulated histories to the measured axis

We used published multiplexed immunofluorescence measurements of fixed MCF-10A cells, untreated or exposed to palbociclib or nocodazole for 24 or 48 h [22]. The previous analysis reconstructed a circular cell-cycle axis from 12 markers using classical multidimensional scaling, with 12,000 embedded cells per condition [34]. Untreated cells at 24 h served as the reference. The resulting population-average molecular trajectories were used to calibrate a mechanistic model of cell-cycle progression and drug-induced arrest [34].

To characterize the population effect of both drugs on cell-cycle progression, we divided the reconstructed cell-cycle axis into 30 bins containing equal numbers of untreated reference cells, starting at M/G1 (Methods). Both treatments induced accumulation in the region corresponding to late G1, despite acting at different stages of the cell cycle. This region contained 27% and 40% of palbociclib- and nocodazole-treated cells, respectively, at 24 h, increasing to approximately three quarters of the population under either treatment at 48 h. To investigate how heterogeneous cellular responses gave rise to these distributions, we developed an event-based population mapping approach that links simulated cellular histories to experimentally observed phenotypes (Fig 1).

**Fig 1.**
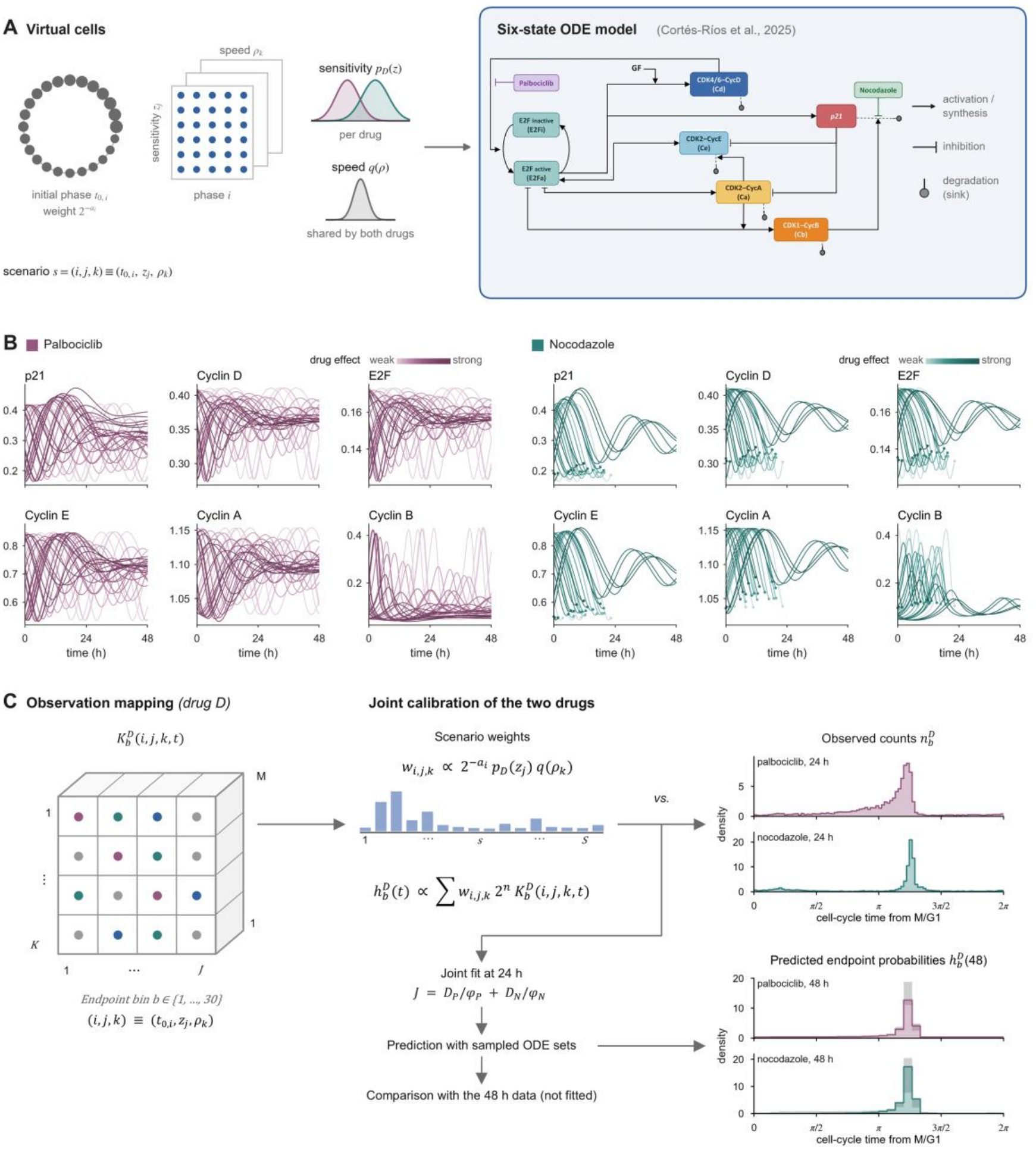
Workflow of the population mapping method. (A) Virtual cells. Each scenario combines an initial cell-cycle phase, drug sensitivity z, and cell-cycle speed ρ. The previously calibrated six-state ODE model [34] supplies the trajectory dynamics. (B) Unweighted scenarios at six effect levels, from none (light) to maximal (dark), across initial phases. Nocodazole-treated cells that reach mitosis are held there (dot). (C) The observation mapping K assigns states from event timing and maps each scenario to probabilities over the 30-bin axis. Population weights *w* combine the phase, sensitivity, and speed contributions to produce the predicted distribution h. Both drugs were fitted jointly at 24 h by minimizing J. The estimated parameters generate the 48 h predictions (distributions in C are illustrative; Fig 3 shows the fitted and predicted distributions).

We simulated the previously calibrated six-state ODE model [34] across initial cell-cycle phases and drug sensitivities, identifying division events from the resulting trajectories. The observation mapping assigned each simulated cell to a marker-defined state and determined its contribution to the experimental axis.

To establish temporal references, we classified untreated cells into four marker-defined states based on RB phosphorylation, DNA content, and phosphorylated histone H3 (pHH3; Fig 2A; S1 Text), after excluding sub-2N cells, a signature of cell death [35]. Assuming exponential population growth and a common cell-cycle duration of 24 h, we used the theoretical cell-age distribution (S1 Text) to convert the measured state fractions into reference transition times. Matching the cumulative state fractions to the cumulative age distribution yielded transitions at 13.6, 19.4, and 23.1 h after division (Fig 2B). These transitions define the reference durations of the marker-defined states, with the G1-like state potentially including quiescent cells.

**Fig 2.**
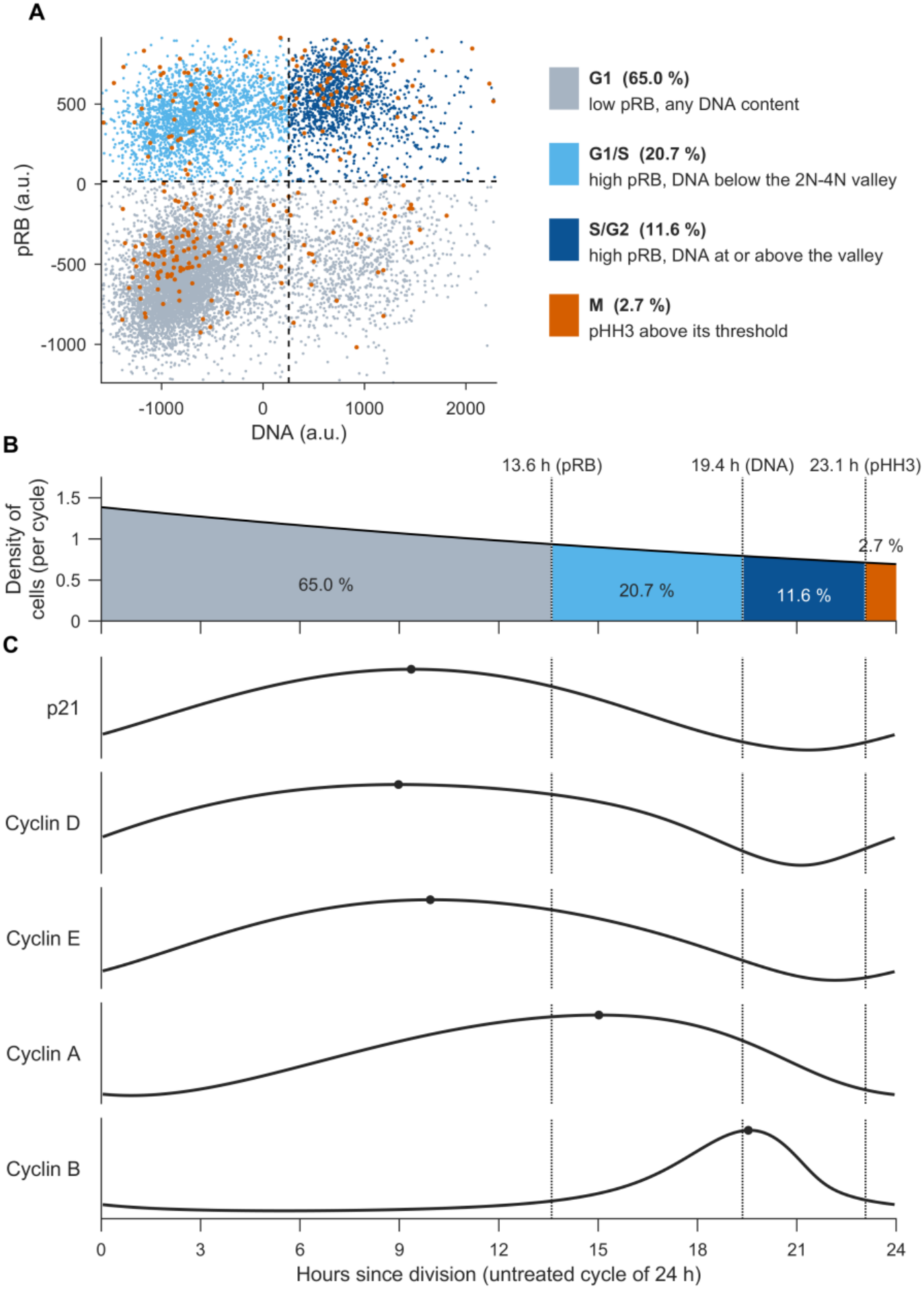
Cell-cycle states defined by markers and the cyclin dynamics of the ODE model. (A) RB phosphorylation against DNA content of the untreated 24 h cells, coloured by state. Dashed lines, the thresholds of RB phosphorylation and of DNA content; M is defined by pHH3 (S1 Text). (B) Theoretical cell-age density (per normalized cycle) for exponential growth with a 24 h cycle. Coloured areas match the state fractions in A, giving transitions at 13.6, 19.4 and 23.1 h after division. (C) The simulated cell-cycle of the ODE model [34], one panel per variable, each scaled to its own range (dot, maximum); dotted lines, the transitions of B. pRB, RB phosphorylation; a.u., arbitrary units.

The application of the reference intervals under treatment required accounting for drug-induced changes in individual cell-cycle dynamics. Simulations using the estimated ODE parameter set [34] showed that cells starting beyond G1 completed a division under palbociclib or reached mitosis under nocodazole. These results, together with the mechanisms of CDK4/6 inhibition and p21-mediated arrest represented in the ODE, motivated an observation mapping in which delays in progression towards mitosis were attributed to G1. The durations of subsequent states were assumed to retain their reference values, with mitotic retention under nocodazole modeled separately. Accordingly, state boundaries were defined relative to the next predicted division, allowing G1 duration to vary with the individual response. Fig 2C shows these intervals alongside the simulated trajectories. Although the reconstructed axis captures the overall progression of cell-cycle markers, individual cells assigned to the same observation state may occupy different regions of the axis. For G1/S, S/G2, and M, phenotypic variability was therefore represented by the empirical distributions of untreated cells within each state, which directly defined the observation probabilities across bins. All empirical distributions were held fixed during calibration.

For G1, the progressive decline in Ki-67 across bins 3–19, consistent with its degradation during G1 [36], supported an age-dependent ordering of untreated cells along the axis. While the time remaining until the next predicted division determined state assignment, the time elapsed since the preceding division informed phenotypic progression within G1. Cell age was scaled by an estimated factor κ to account for potential changes in this relationship under treatment, and its percentile within the reference G1 interval was matched to the corresponding percentile of the empirical G1 distribution. Cells whose scaled age exceeded this interval were mapped to a fitted distribution representing prolonged cell-cycle exit, termed the resting site (S1 Text, section S2). Under nocodazole, the observation mapping incorporated an additional event associated with activation of the spindle-assembly checkpoint, which is not directly represented in the ODE model. Cells reaching mitosis were held for a variable duration before exiting without division and retaining replicated DNA [37]. During mitotic retention, their contributions to the experimental bins were determined by the empirical distribution of mitotic cells from the 24 h nocodazole data. Following mitotic exit, the age-dependent mapping established for G1 was applied using the time elapsed since exit instead of time since division.

The resulting population distributions were reconstructed by combining the observation probabilities associated with each simulated event history, weighted by its frequency in the population and the number of descendants generated. Thus, the same event histories informed both the phenotypic representation of individual cells and their contributions to population composition.

### Joint calibration at 24 h with a shared observation mapping

We jointly fitted the 24 h distributions for both drugs using a common 24 h reference cycle [34] and shared parameters describing the relationship between G1 age and phenotype (κ) and the resting-site distribution. Drug-specific parameters accounted for heterogeneity in cellular responses. For palbociclib, drug sensitivity was represented by a normal distribution. For nocodazole, however, the drug-effect function approached saturation across the upper range of the sensitivity grid, limiting the ability to distinguish between cells with different sensitivities. Introducing a sensitivity distribution improved the objective function by less than one unit despite adding two parameters. We therefore fixed nocodazole sensitivity at maximal effect and represented between-cell variability only in mitotic retention duration using a gamma distribution. The joint calibration captured the main features of both 24 h distributions, including the common accumulation peak, the preceding shoulder under palbociclib, and the small fraction of nocodazole-treated cells near the start of the cycle, which the model attributed to cells exiting mitosis without division (Fig 3A–B). Agreement between fitted and measured distributions was quantified using the Hellinger distance, which ranges from 0 for identical distributions to 1 for distributions with no overlap. The distances between fitted and pooled experimental distributions were 0.117 for palbociclib and 0.100 for nocodazole. To assess the influence of parameter uncertainty, we simulated every compatible population parameter set (S1 Text, section S3.1) on a sample of plausible ODE parameter sets consistent with the original model calibration [34] (S1 Fig). The resulting range of predicted distributions covered most of the observed phenotypic distributions.

**Fig 3.**
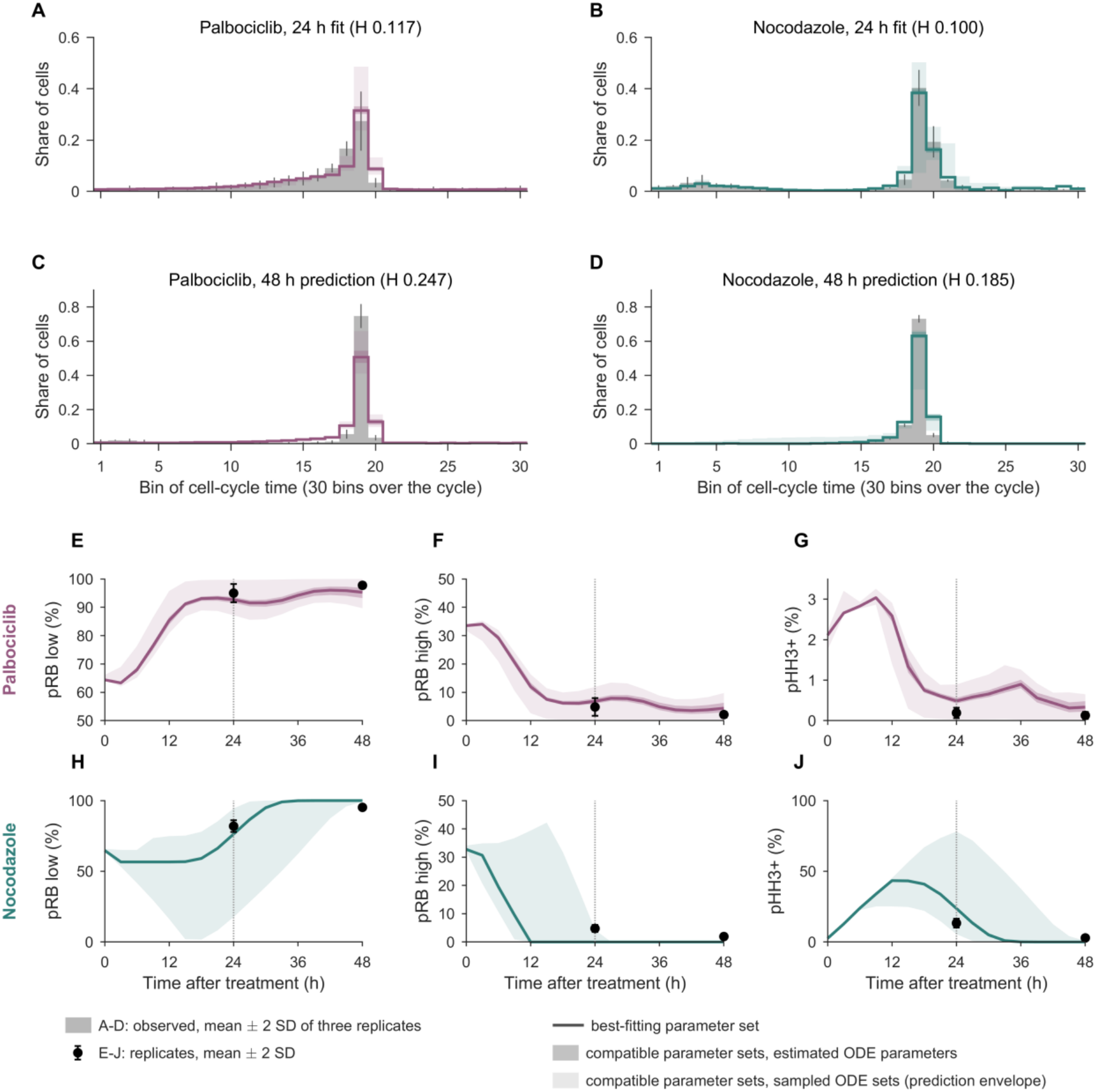
Joint calibration and temporal prediction. (A, B) Measured 24 h distributions (grey bars, mean ± 2 SD of three replicates) and fitted distributions (line) on the 30-bin axis. (C, D) Predictions at 48 h with parameters fixed at their 24 h estimates. Titles report the Hellinger distance H. (E–J) Fractions in the three marker classes over time: palbociclib (E–G) and nocodazole (H–J). Points, mean ± 2 SD of replicates; dotted line, 24 h. Marker-class shares were not fitted. In all panels, lines show the best-fitting parameter set; dark bands, compatible parameter sets with the estimated ODE parameters [34]; light bands, predictions with compatible ODE parameter sets (envelope) [34,39,40]. pRB, RB phosphorylation; pHH3+, pHH3-positive.

The estimated age-scaling factor (κ = 0.8225) indicated that, for a given time since mitosis, treated G1 cells mapped to phenotypic positions corresponding to younger untreated cells. Once the scaled cell age reached the upper limit of the reference G1 interval, cells were mapped to the resting-site distribution representing prolonged cell-cycle exit [24]. The estimated centre of this distribution was located in bin 19 (1.35π), with a standard deviation of 0.1125π, consistent with the accumulation peak observed under both treatments. The inferred distributions of cellular response properties provided further insight into the dynamics underlying these phenotypic changes. For palbociclib, the sensitivity distribution had a mean of 0.1125 and a standard deviation of 0.30 on the drug-specific log scale. According to this distribution, 15–21% of starting cells had sensitivities low enough to permit division even when treatment began immediately after birth (S2 Fig A–B). For nocodazole, the estimated distribution of mitotic retention times had a mean of 19.1 h and a between-cell standard deviation of 2.4 h (S2 Fig C–D). All seven estimated parameters had bounded profile intervals within the search grids (S3 Fig), and numerical checks at the estimated κ supported the grid minimum (S4 Fig).

To further assess how the inferred cellular responses translated into changes in population composition, we compared the predicted and measured fractions of the marker-defined cell classes (Fig 3E–J). The model captured the main changes under both treatments. Under palbociclib, the increase in cells with low RB phosphorylation was accompanied by a decrease in cells with high RB phosphorylation and those positive for pHH3. Under nocodazole, the model predicted transient mitotic accumulation followed by a predominance of cells with low RB phosphorylation. At 24 h, the prediction envelopes overlapped the measured fractions of all three marker classes under both treatments, with broader envelopes for nocodazole reflecting greater sensitivity of the predicted population composition to the biochemical model parameters.

Additionally, because prolonged mitosis can lead to cell death [38], we examined selective loss of held cells post hoc. Reweighting their contribution improved agreement with the measured mitotic fraction but increased the Hellinger distance from 0.100 to 0.118 when half of the held cells were removed (S5 Fig A). This highlights the value of complementary measurements for distinguishing mitotic retention from cell survival.

### Prediction at 48 h

Without refitting, the model predicted the increased accumulation of cells at 48 h, with both distributions peaking in bin 19 and reproducing the overall shape of the measured distributions (Fig 3C–D). The predicted fractions of cells across bins 17–20 were 78% for palbociclib and 95% for nocodazole, compared with 85% and 92% measured experimentally, respectively. The corresponding Hellinger distances for the full 48 h distributions were 0.247 and 0.185. The model also captured the predominance of cells with low RB phosphorylation and the decrease in the other marker classes under both treatments (Fig 3E–J), although under nocodazole it predicted almost no cells with high RB phosphorylation or positive for pHH3 at 48 h (at most 0.8% across all evaluated parameter sets), whereas 1.9% and 2.9%, respectively, remained in the measurements. Additional marker measurements allowed us to assess the consistency of the inferred cellular histories with the observed molecular phenotypes. Under nocodazole, the model predicted that 43% of the population at 48 h had exited mitosis without division. Cells with replicated DNA and low RB phosphorylation, a phenotype consistent with this response, accounted for 45% of the treated population, compared with 9% of untreated cells. Although this phenotype is not specific to mitotic exit without division, its enrichment under nocodazole supports the inferred response. Furthermore, within each time point, populations with longer predicted times since division or mitotic exit exhibited lower measured fractions of Ki-67-positive cells (S5 Fig B, C), consistent with the progressive loss of Ki-67 during cell-cycle exit [36]. Together, these comparisons support the biological consistency of the inferred cellular histories beyond their ability to reproduce the distributions along the cell-cycle axis.

### Drug sensitivity and the fate of each cell

The inferred cellular histories revealed how differences in initial cell-cycle phase and drug-response properties shaped the fate of individual cells and the temporal evolution of the population (Fig 4; S2 Fig). Under palbociclib, highly sensitive cells treated in early G1 arrested without division, whereas cells closer to G1/S or with lower sensitivity were more likely to divide before their daughters arrested. Cells with the lowest sensitivity could undergo successive divisions (Fig 4A; S2 Fig A–B). The probability of arrest without division decreased from 76% among cells treated during the first half of G1 to 22% among those treated during its second half. Cells that divided generally completed their first division within 24 h, with subsequent divisions occurring during the second day (S2 Fig E). At 24 h, 33% of starting lineages had arrested without division, 53% had divided before their daughters arrested, and 13% remained cycling. The fraction of cycling lineages was predicted to decrease to approximately 5% at 48 h. These results are consistent with the mechanism of CDK4/6 inhibition and previous live-cell measurements showing that the response to palbociclib depends on cell-cycle progression at the time of treatment [41–43]. Under nocodazole, the initial cell-cycle phase determined whether cells arrested before reaching mitosis through the mechanism represented in the ODE model or entered mitosis and subsequently exited without division (Fig 4B; S2 Fig C–D). With fixed biochemical ODE parameters, all cells treated during the first half of G1 and 71% of those treated during its second half remained in G1. Cells following the alternative route entered mitosis predominantly during the first 12 h of treatment, with mitotic exit occurring between 19 and 30 h after treatment onset (10th–90th percentiles; S2 Fig F). Thus, whereas most palbociclib-treated lineages had completed their final division or arrested without division by 24 h, 57% of nocodazole-treated cells arrested before mitosis, with the remainder contributing to changes in population composition upon mitotic exit.

**Fig 4.**
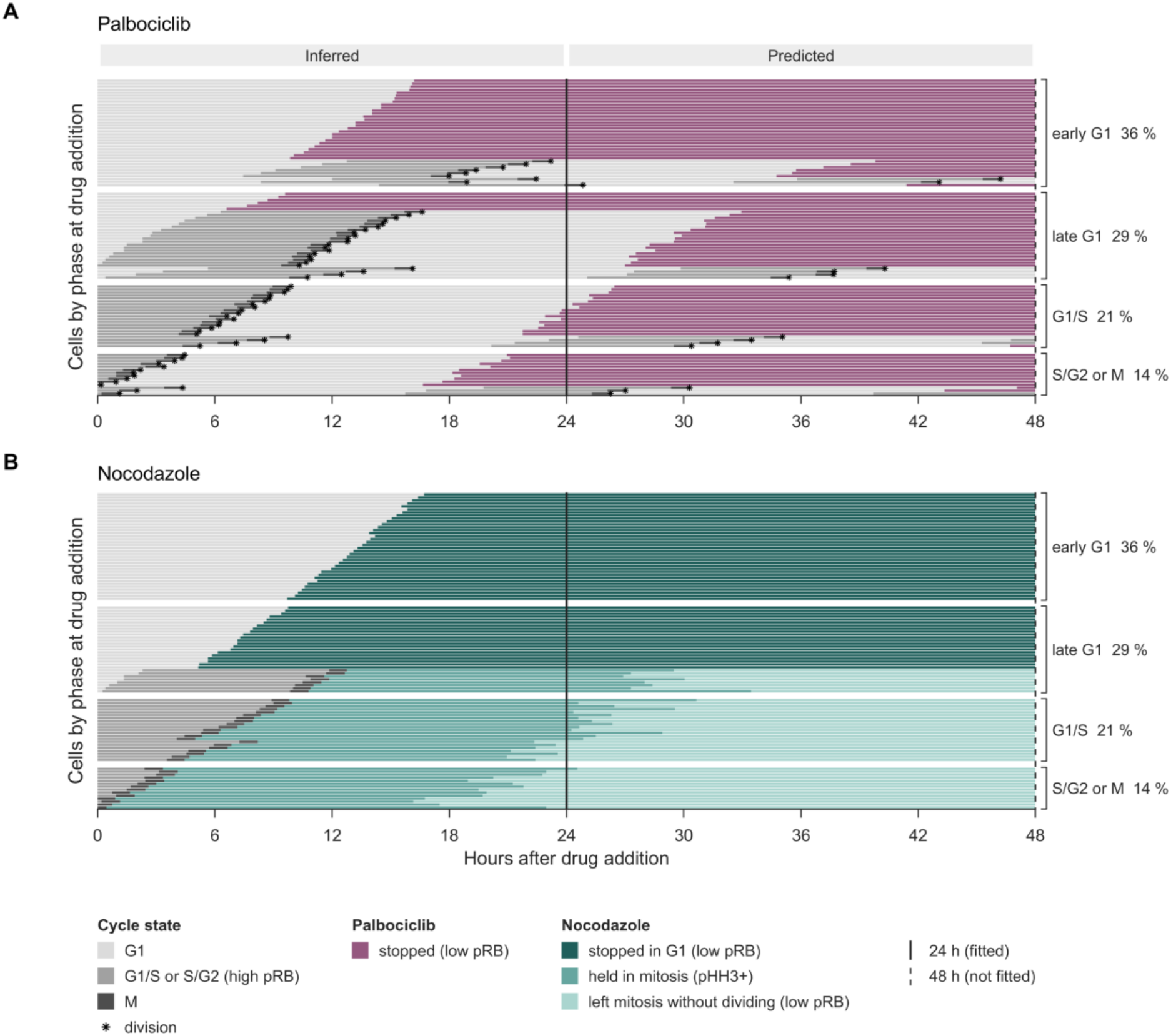
Simulated cell histories. Each line follows one cell present at treatment onset and one daughter after each division (100 starting cells per drug, divided among initial phases and histories in proportion to their model frequencies). Colour indicates state; asterisks mark divisions. Lines are grouped by initial phase (brackets give the starting fractions). The solid vertical line marks 24 h, the time of the fitted distributions: histories up to it are inferred, and from 24 to 48 h (dashed line) they are predicted. (A) Palbociclib. (B) Nocodazole. A cell that will not divide again is drawn in G1 until the model places it at the resting site, when its time since mitosis reaches 16.5 h. pRB, RB phosphorylation; pHH3+, pHH3-positive.

The distinct cellular histories inferred for each treatment motivated an analysis of the relative contributions of initial cell-cycle phase and drug-response properties to heterogeneity in cell fate (Methods; S6 Fig). Under palbociclib, initial phase and its interaction with drug sensitivity explained 44% and 43% of fate heterogeneity at 24 h, respectively, while sensitivity alone accounted for 12%. At 48 h, initial phase, the interaction and sensitivity alone were predicted to explain 49%, 36% and 15%, respectively, indicating that the influence of drug sensitivity on cell fate depended strongly on the phase at which cells encountered treatment. Under nocodazole, with sensitivity fixed at maximal effect, initial phase accounted for 84% of fate heterogeneity at 24 h, while variability in mitotic retention duration explained the remaining 16%. By 48 h, after cells had exited mitosis, the predicted differences in cell fate were entirely attributable to their initial cell-cycle phase. Thus, by relating the observed phenotypic distributions to individual response histories, the approach revealed how the determinants of cell fate differed between treatments and how their contributions to population heterogeneity evolved over time.

### Recovery of known distributions from synthetic data

To assess the recovery of individual response properties, we generated synthetic 24 h distributions using the estimated response distributions and eight alternatives with different means or standard deviations (Table A in S1 Text). For each case, we fitted 20 data sets using the same calibration procedure as for the experimental data, with κ, cell-cycle speed, and biochemical ODE parameters fixed at their generating values (Methods; S7 Fig A–D). The 95% profile intervals contained the true parameter values in 80–100% of the data sets. Median estimates recovered the true means and standard deviations of palbociclib sensitivity (within 0.025 and 0.038, respectively) and retention time (within 12 and 2 min, respectively; S7 Fig B, D). Estimates of palbociclib cell-fate fractions and nocodazole mitotic fractions at 24 h were also accurate, with maximum deviations of 2.2 and 0.6 percentage points from their true values, respectively (S7 Fig E–F).

The 24 h distributions also allowed the detection of two separated groups of cells and the recovery of their proportions and means. We simulated 20 data sets with two groups that differed in palbociclib sensitivity (70% of cells around −0.2 and 30% around 0.45) or in mitotic retention time (half of the cells around 15.5 h and half around 21.5 h). These data sets, and 20 control data sets with a single population, were fitted with one and with two components, retaining the second component when J decreased by more than 7.81 (Methods). The model identified two subpopulations in 16 of 20 palbociclib and 18 of 20 nocodazole synthetic data sets when two groups were present, while identifying a single population in all 20 palbociclib and all 20 nocodazole control data sets (S7 Fig G). Median estimates recovered the proportions and means of both groups (within 0.01 and 0.02, respectively, for palbociclib sensitivity; for retention time, the proportions exactly and the means within 4 min; S7 Fig B, D). Although the standard deviation within each group was less well constrained than with a single population, the 24 h fates and mitotic fractions predicted from these fits differed from their true values by at most 1.4 and 0.1 percentage points (S7 Fig E, F).

## Discussion

We developed an event-based population modeling approach that links mechanistically predicted cellular histories to experimentally defined phenotypes. Applied to two cell-cycle inhibitors, the approach quantified the contributions of distinct cellular histories to accumulation in a similar region of the cell-cycle axis: arrest before or after division under palbociclib, and arrest before mitosis or following mitotic exit under nocodazole.

The inferred responses to palbociclib illustrate how drug sensitivity and cell-cycle phase at treatment onset jointly determine cellular outcomes (S2 Fig; S6 Fig). Cells with similar sensitivity could follow different histories depending on their initial phase, resulting in an arrested population comprising both cells present at treatment onset and their descendants. This dependence on timing is consistent with live-cell studies showing that CDK4/6 activity remains necessary until S-phase entry [42] and that cells beyond this transition can divide before arresting [43]. The inferred sensitivity distribution also revealed a weakly inhibited minority, 15–21% of cells, capable of dividing even when treatment began immediately after mitosis. Although continued cycling under palbociclib has been described as fractional resistance associated with cell-cycle plasticity [21], most of these lineages were predicted to arrest after one or two additional divisions. This interpretation is consistent with the decline in the predicted cycling fraction between 24 and 48 h and the observed decreases in high-RB-phosphorylation and pHH3-positive fractions.

Among the lineages still cycling after 24 h of palbociclib exposure, approximately half had progressed beyond G1, while the remainder were in G1 but were predicted to divide within the following day. These differences in cell-cycle progression may create distinct windows of susceptibility to phase-specific treatments, particularly because the effects of combining CDK4/6 inhibitors with cytotoxic agents depend on drug order and schedule [44]. Given the importance of population composition in adaptive therapy [45,46], estimates of the cycling fraction and timing of subsequent events could help evaluate alternative treatment strategies.

Under nocodazole, cells either arrested in G1 or progressed to mitosis and subsequently exited without division, with the timing of mitotic entry and the imposed retention duration determining the relative contributions of mitotic and postmitotic cells to the population over time. Both routes are supported by previous experimental observations. Arrest in G1 associated with p21 has been reported following microtubule depolymerization in a subset of breast cancer cell lines [47], whereas mitotic slippage through cyclin B degradation can lead to subsequent cell-cycle arrest [48,49]. The latter response may depend on the time spent in mitosis rather than on tetraploidy alone [50,51], highlighting the importance of the events preceding cell-cycle exit. The comparison of predicted and measured mitotic fractions at 24 h further suggests that both the duration of mitotic retention and cell survival may contribute to the temporal evolution of the population and should be considered when modeling the response to nocodazole.

The accumulation of cells in a similar region of the cell-cycle axis under both treatments motivated the use of a shared resting-site distribution to describe the phenotype associated with prolonged cell-cycle exit. Within this formulation, the estimated age-scaling factor κ accounted for changes in the relationship between time since mitosis and phenotypic progression through G1 under treatment (S3 Fig A). These changes may reflect differences in postmitotic molecular dynamics, including those of CDK2 activity and Ki-67 [36,52,53]. By incorporating this relationship into the observation model, the approach accounts for phenotypic changes without requiring an explicit mechanistic representation of all measured cell-cycle markers.

This formulation complements existing mechanistic population modeling approaches that infer distributions of individual properties from single-cell measurements [5,7,54,55], as well as structured population models that account for age, phase, and division history [12,13]. In our approach, the timing of events additionally informs how individual trajectories are represented within the measured phenotypic space. In particular, the time elapsed since a previous event and the time remaining until a subsequent event can provide complementary information when cellular progression is perturbed. In establishing these relationships, principles of ergodic analysis and age-structured population modeling provide a complementary theoretical basis for relating cellular age and progression to snapshot distributions [17–19]. Synthetic recovery experiments further showed that the means and relative abundance of separated response groups could be recovered under the assumed model, illustrating how phenotypic distributions constrain different aspects of individual heterogeneity. Additional longitudinal measurements could further refine the observation mapping by characterizing how treatment affects the timing of biological events and how these changes are reflected in the measured molecular profiles.

Such measurements could also help identify response pathways that require a more detailed mechanistic description. Accounting for cell-cycle exit from S/G2 under palbociclib [56] or explicitly representing spindle-assembly checkpoint regulation under nocodazole [37], for example, could help distinguish additional cellular histories. A more detailed characterization of these histories could, in turn, inform the inference of individual properties and their evolution over time. In particular, examining responses under different exposure conditions and across successive generations could help establish whether drug sensitivity remains stable or changes during treatment [57,58].

The proposed approach could be extended to systems in which observable phenotypes depend on individual response histories. Its implementation requires defining the properties of interest, the events through which their variability influences the response, and experimental references linking those events to the measured phenotypes. For example, in bacterial populations exposed to antibiotics, differences in individual growth dynamics and transitions between physiological states contribute to heterogeneous treatment responses [2]. The timing of growth arrest and recovery could provide references for interpreting distributions of metabolic activity and inferring variability in antibiotic sensitivity or recovery capacity. Similarly, studies of cellular differentiation have demonstrated how heterogeneous individual trajectories contribute to population-level outcomes and how their progression can be investigated using single-cell snapshots [3,10,11]. Within the proposed formulation, commitment events and subsequent developmental transitions could provide temporal references for relating mechanistic trajectories to experimentally characterized molecular or functional phenotypes, enabling inference of individual properties that influence differentiation outcomes. More broadly, by exploiting the temporal information encoded in mechanistic trajectories, the proposed approach offers a means of extracting information about individual dynamics from cross-sectional measurements and using it to guide the design of experiments that distinguish alternative mechanisms underlying population heterogeneity.

## Materials and methods

### Event-based population mapping: general formulation

The proposed approach integrates three components: a mechanistic model that describes how individual properties give rise to distinct trajectories and event histories; an observation model that relates these histories to experimentally measured phenotypes; and a population model that combines individual contributions to predict population distributions. Biological events play two complementary roles: they provide temporal references for interpreting individual phenotypes and may alter the number of individuals contributing to the observed population. Comparison of predicted and measured distributions allows inference of the variability in individual properties underlying the population response.

#### Individual dynamics and event histories

Let **x***_i_*(*t*) denote the mechanistic state of individual *i* at time *t*, and **θ** the parameters common to the population, including parameters of shared event rules where applicable. Individual properties **ξ***_i_* are drawn from a distribution *p_g_*(**ξ** ∣ **η**), where **η** parameterizes population heterogeneity and *g* denotes the experimental condition. These properties may determine initial states, individual-specific mechanistic parameters, or response to a perturbation. For an ODE-based model, the dynamics between events can be written as

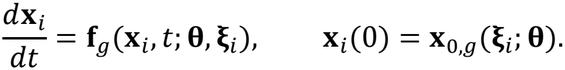

Differences in individual properties may lead to differences in the occurrence, timing, and sequence of biological events. Events are identified from trajectories or specified by additional deterministic or stochastic transition rules. They may modify states, generate descendants, or remove individuals. We refer to a starting individual with properties **ξ**, together with any descendants it generates and their trajectories and event histories, as a lineage, and ℒ*_g_*(*t*; **ξ**, **θ**) denotes the set of observable individuals from that lineage at time *t*. Without division or replication, a surviving lineage contains only its starting individual. The formulation also accommodates stochastic and agent-based models that generate such histories.

The mechanistic model thus provides the trajectories and event histories of observable individuals, which inform their phenotypic representation, as well as the number of individuals contributed by each lineage at the time of measurement.

#### Event-based observation mapping

Mechanistic state variables need not correspond directly to the variables measured experimentally. However, an individual’s progression relative to biological events can provide information about its phenotype. For example, individuals with similar times since a preceding event may differ in their progression towards a subsequent event and consequently exhibit different phenotypes.

For each observable individual *l*, the feature vector **χ***_l_*(*t*) is obtained from its trajectory and event history. Features may include the current state, event identity and sequence, time since preceding events, time remaining until subsequent predicted events, and event counts. Features involving subsequent events are obtained from trajectories simulated beyond the observation time and therefore depend on the ability of the mechanistic model to predict their timing and occurrence. The observation model uses these features to define the probability of observing individual *l* in phenotypic bin or category *b*:

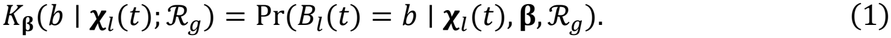

Here, *B_l_*(*t*) is the bin or category in which individual *l* is observed at time *t*, **β** denotes observation-model parameters and ℛ*_g_* denotes the reference distributions used to establish relationships between event-related features and measured phenotypes, which may be shared across conditions. The observation kernel *K***_β_** defines a conditional probability distribution over the phenotypic space, with nonnegative probabilities that sum to one for each observable individual. The phenotypic space may be a discretized continuous coordinate, molecular or functional categories, or a multidimensional representation of measurements.

To construct the observation kernel, reference distributions can be used to characterize how individuals with specific phenotypes are distributed across the measured phenotypic space. Features derived from simulated trajectories and event histories are then used to identify the appropriate reference distribution for each individual. The corresponding bin probabilities may directly define the observation kernel or be further refined when additional relationships between event-related features and measured phenotypes are available.

Let *u* denote an event-related time contained in or derived from the feature vector, such as the time elapsed since a preceding event or the time remaining until a subsequent predicted event. If a measured phenotypic coordinate *Y* is ordered with respect to this time in the reference population, its predicted value *y* can be obtained by matching the individual’s temporal percentile to the corresponding percentile of the measured coordinate:

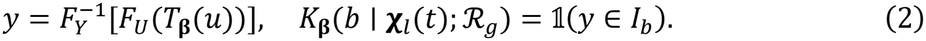

The functions *F_U_* and *F_Y_* are the reference cumulative distributions of event-related time *U* and measured phenotypic coordinate *Y*, respectively, selected according to the individual’s features, and *F^-1^_Y_* is the generalized quantile function. Here, *U* and *Y* denote variables in the reference population, whereas *u* and *y* denote the corresponding time and predicted coordinate of a simulated individual. The transformation *T***_β_** allows the relationship between temporal and phenotypic progression to differ from that of the reference population without modifying the mechanistic dynamics. The temporal reference distribution may be obtained from experimental measurements or theoretical descriptions of the population, for example from the age structure of a population in balanced growth.

For transformed times within the reference interval, the individual is assigned to the bin containing the predicted value (*y*), where 1 is the indicator function and *I_b_* the interval of the observed coordinate that defines bin *b*. When the event-related time falls outside the applicable reference interval, or when an ordered relationship between temporal progression and phenotype cannot be established, observation probabilities can instead be specified using appropriate phenotypic distributions obtained from ℛ*_g_* or parameterized by **β**.

Thus, different relationships between individual histories and measured phenotypes can be incorporated into the same observation kernel, with quantile matching representing one possible construction when an ordered relationship can be established.

#### Population aggregation and inference

The observation kernel describes the contribution of an individual with a given history to the measured phenotypic space. To reconstruct the population distribution, these contributions are weighted according to the frequency of the starting properties generating each history and the number of observable individuals produced by each lineage. The predicted fraction in bin *b* at time *t* is:

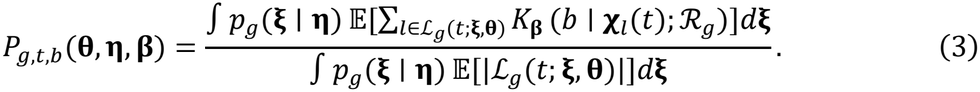

The numerator represents the expected contribution to a given bin per starting individual, whereas the denominator represents the expected total number of observable individuals per starting individual. The expectation is conditional on *g*, **ξ** and **θ** and accounts for stochastic dynamics and events; for deterministic histories it reduces to the corresponding lineage contribution. Provided the denominator is positive, the normalization yields a probability distribution over the observed population rather than over starting lineages. Integrals are replaced by weighted sums for discrete distributions. Thus, the predicted distribution **P***_g_*_,*t*_ depends jointly on the mechanistic parameters, population heterogeneity and observation mapping.

Equation 3 provides the link between heterogeneity in individual properties and the population distributions accessible experimentally. With the mechanistic parameters fixed, for example at values from an earlier calibration, the population and observation parameters are estimated by minimizing a discrepancy between predicted and measured distributions:

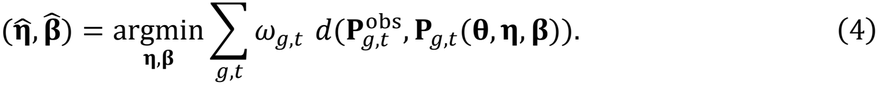

Here, *P^obs^_g,t_* is the observed population distribution, *d* is a discrepancy measure, and *ω_g_*_,*t*_ denotes its weight. Depending on the available data and on the level of heterogeneity to be inferred, some or all mechanistic parameters can also be estimated by including them in the optimization. Beyond predicting population distributions, the estimated model allows the contributions of different individual properties and event histories to each observed phenotype to be characterized by normalizing their contributions in the numerator of Equation 3 within each bin. Distinguishability between alternative histories depends on their predicted contributions to the measurements and on the constraints imposed by the mechanistic model and the reference distributions.

### Cell-cycle application: data and mechanistic simulations

We applied the formulation to published multiplexed immunofluorescence measurements of MCF-10A cells, untreated or exposed to 1 μM palbociclib or 5 μM nocodazole for 24 or 48 h, with three replicates per condition [22,34]. The circular cell-cycle axis reconstructed from 12 markers [22,34,59] was divided into 30 bins of equal untreated reference-cell frequency after excluding sub-2N cells. Four observation states (G1, G1/S, S/G2 and M) were defined using RB phosphorylation, DNA content and pHH3. The data processing, thresholds and classification rules [60–64] are described in S1 Text, section S1.

The previously calibrated six-state ODE model [34] describes p21, active E2F and cyclins D, E, A and B. Its biochemical parameters (**θ**) were held fixed during population calibration. Simulations were started from 250 initial phases equally spaced along the untreated cycle and weighted according to the age structure of an exponentially growing population [62,65]. Division times were identified from cyclin B oscillations and return towards M/G1. The individual properties **ξ** comprised initial phase and drug sensitivity for palbociclib, or initial phase and mitotic retention duration for nocodazole, whose sensitivity was fixed at maximal effect. Under palbociclib, daughter cells were assumed to inherit the drug sensitivity of their mother cell, such that sensitivity remained constant within each lineage across successive divisions. A narrow, fixed numerical average over cell-cycle speeds was used to reduce discretization effects (S1 Text, sections S1–S2).

### Observation mapping and population inference

Reference state intervals were obtained by matching untreated marker-state fractions to the cumulative age distribution for an exponentially growing population with a common 24 h cycle [17,18,62]. Under treatment, the observation state was assigned from the time remaining until the next predicted division (or mitotic entry under nocodazole), whereas progression within G1 was mapped using age since division or mitotic exit as the event-related time *u*. G1 age was scaled by κ before quantile matching (*T***_β_**(*u*) = *κu* in Equation 2); prolonged cell-cycle exit was represented by a resting-site distribution. Other states used empirical conditional bin distributions. Nocodazole-induced mitotic retention and exit without division were implemented by an additional event rule because the ODE does not resolve the spindle-assembly checkpoint. The retention kernel was derived from 24 h nocodazole-treated mitotic cells; other empirical kernels were derived from untreated 24 h cells and held fixed. Lineage contributions were weighted by the number of descendants under palbociclib; nocodazole lineages did not produce daughters. The full mapping and discrete implementation of Equation 3 are given in S1 Text, section S2.

We jointly fitted the 24 h bin distributions using multinomial deviance weighted by between-replicate dispersion (Equation S24 in S1 Text). The seven estimated parameters were the shared observation parameters **β** = (*κ*, *c*, *s*), describing G1-age scaling and resting-site centre and spread, and the population parameters **η** = (*μ_z_*, *σ_z_*, *k_H_*, *μ_H_*), describing the normal distribution of palbociclib sensitivity and gamma distribution of nocodazole retention duration. We evaluated the 48 h distributions without refitting, quantified agreement by Hellinger distance [66], and assessed sensitivity to compatible population parameter sets, alone and on 120 biochemical ODE parameter sets sampled from the 95% profile-likelihood intervals of the earlier calibration [34,39,40,67], in addition to the estimated set. The prediction envelopes are ranges over evaluated parameter sets, not confidence intervals. The calibration, profile intervals and prediction procedure are detailed in S1 Text, section S3.

### Complementary analyses and recovery of synthetic distributions

We characterized cell fates with the best-fitting parameter set by counting each starting lineage once, and endpoint population composition by weighting descendants. A post hoc reweighting analysis evaluated selective loss of nocodazole-treated cells without introducing dynamic death into the primary model; because normalizing the endpoint distributions cancels uniform loss, survival probabilities were applied either to cells held in mitosis or to cells at the resting site (S5 Fig A). We quantified how much of the heterogeneity in lineage fate (palbociclib: G1 without prior division, G1 after division, or G1/S, S/G2 or M; nocodazole: G1 arrest, held in mitosis, exit from mitosis without division, or cycling) was attributable to initial phase, drug sensitivity, their interaction and residual variation, using the Gini impurity [68], defined as the probability that two randomly selected lineages have different fates. Because initial phase and sensitivity were independently distributed in the model, their contributions and interaction could be separated using conditional fate probabilities.

Synthetic recovery was assessed by fitting 20 simulated data sets for each of 11 scenarios with known response distributions, including two-component distributions, with the ODE parameters, age-scaling factor and numerical speed scheme fixed at their generating values. Each data set had three replicates per drug: bin probabilities were drawn from a Dirichlet distribution centred on the expected 24 h fractions, with a concentration reproducing the measured between-replicate dispersion, and counts from a multinomial distribution with the measured replicate sizes. Each fit re-estimated the resting site and both response distributions, with the between-replicate dispersion and profile intervals obtained as for the experimental data. Data sets with two groups, and controls generated from the estimates (each drug in turn), were also fitted with two components for one drug (two normals or two gammas). We compared models with one or two components, re-estimating the parameters of the other drug and the resting site in each fit. Two subpopulations were considered detected when the two-component model reduced the objective function (J) by more than 7.81 relative to the single-component model, using a nominal threshold corresponding to three additional parameters.

## Acknowledgments

Use of AI tools: Claude Code (Anthropic) was used to write the analysis code, including scripts for model fitting, computation of results, and figure generation. Claude was also used to assist in drafting and revising the manuscript and to check the text, code, and figures for consistency and errors. The authors reviewed all code, re-ran the analyses from the original input files, and reviewed and verified the manuscript and figures. All scientific interpretations and conclusions are those of the authors, who take full responsibility for the content of this article.

## Data availability statement

The multiplexed MCF-10A single-cell imaging data are publicly available [22]. The code package, including simulation and observation-mapping scripts for all reported tables and figures is publicly available on Zenodo (https://doi.org/10.5281/zenodo.24979221).

## Author contributions

J. Cortés-Ríos: software, conceptualization, formal analysis, investigation, data curation, writing – original draft, and writing – review & editing. M. Rodriguez-Fernandez: writing – review & editing, project administration, and funding acquisition.

## Supporting information

**S1 Text. Supplementary methods.** Experimental data and mechanistic simulations (S1); observation mapping and population aggregation (S2); calibration, numerical robustness and temporal prediction (S3); and cases of the synthetic recovery test (Table A).

## Supplementary Figures

**S1 Fig.**
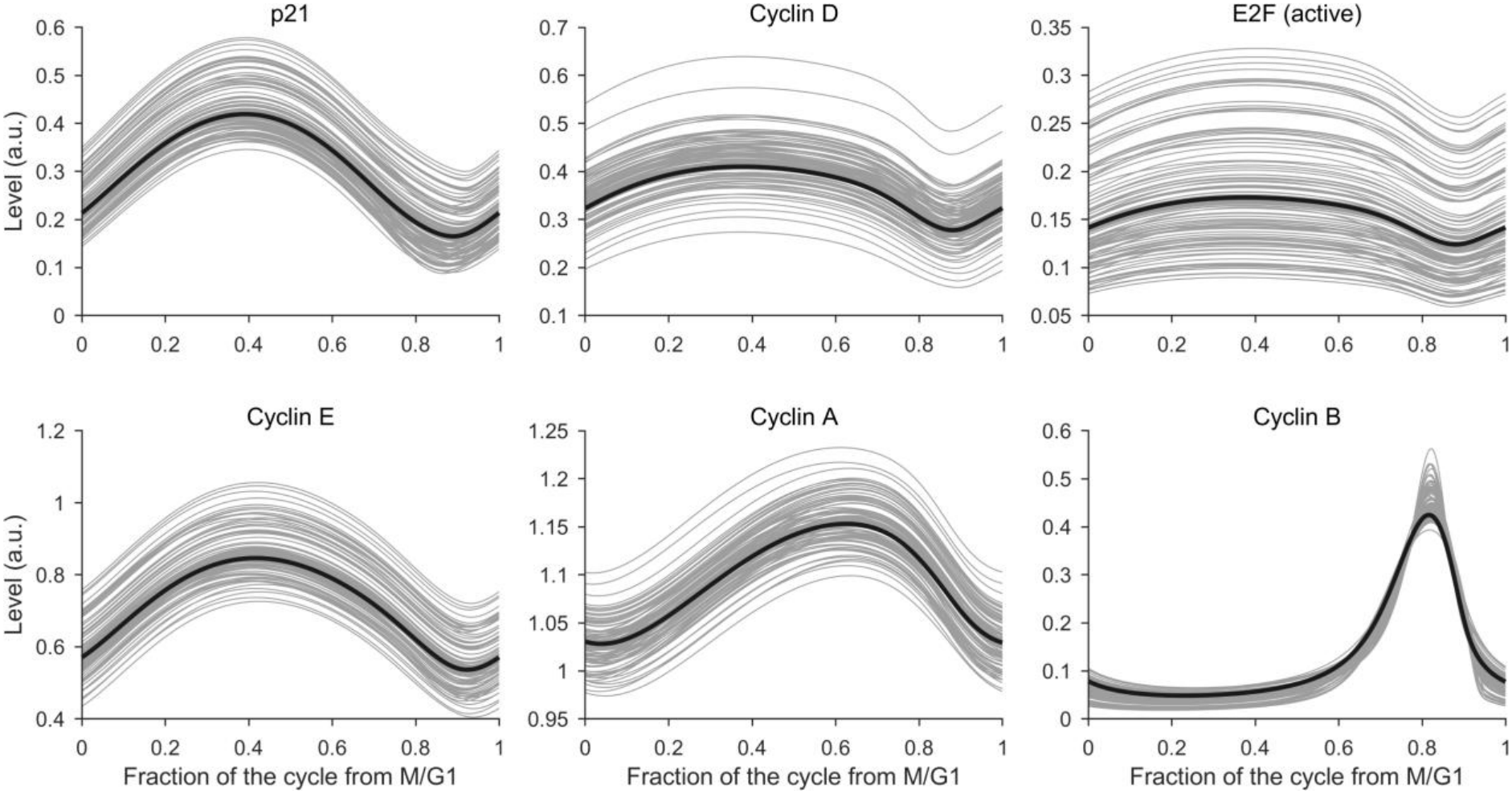
ODE parameter sets of the prediction envelope. Six state variables over one cycle from M/G1 for the sampled ODE sets (grey) and the estimated set [34] (black). a.u., arbitrary units.

**S2 Fig.**
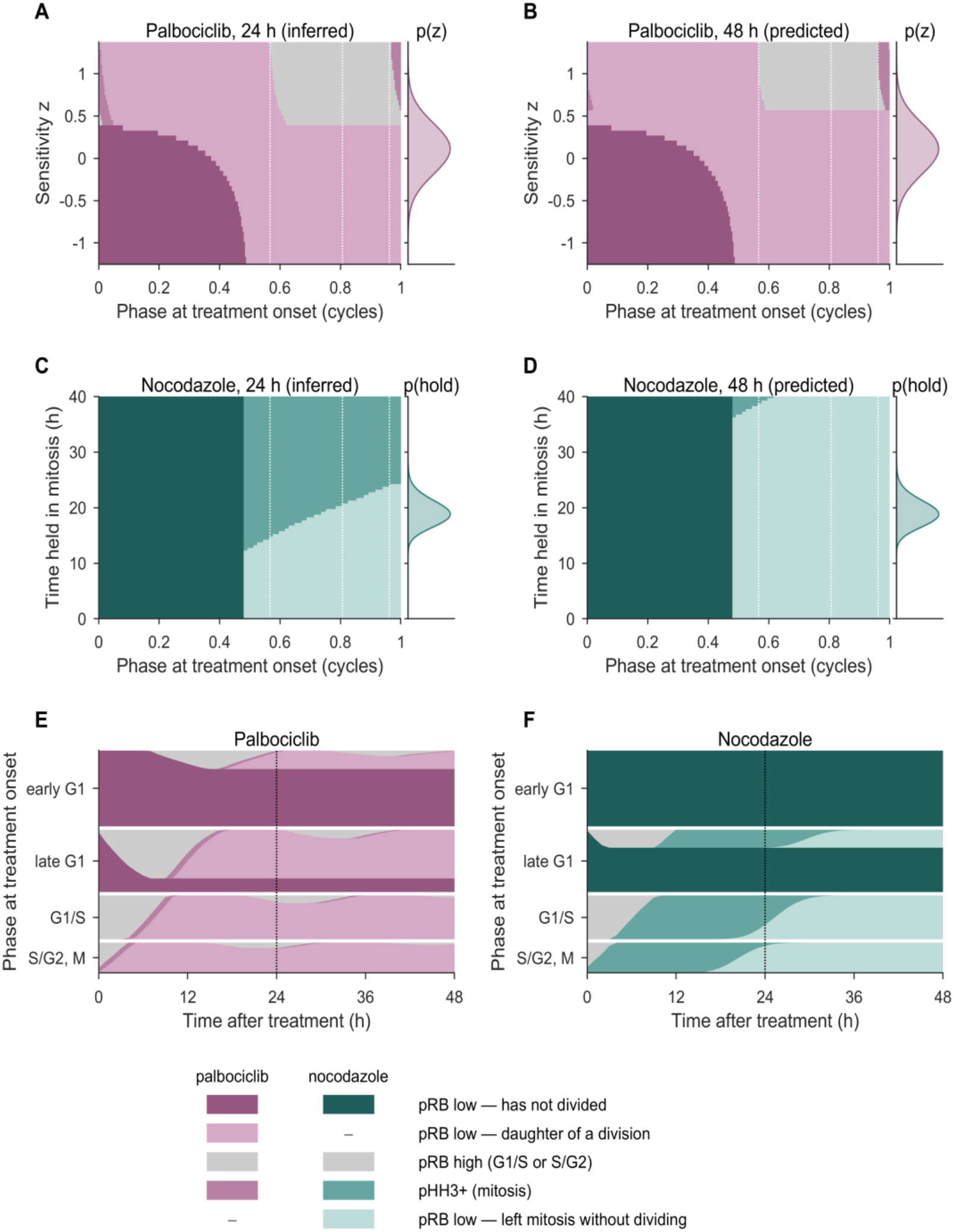
Predicted class by initial phase and sensitivity or hold duration. (A–D) Most likely class at 24 h (inferred) and 48 h (predicted): palbociclib (A, B), by initial phase and sensitivity z (higher z, weaker effect); nocodazole (C, D), by initial phase and hold duration. The fitted distribution of sensitivity or hold duration appears beside each map. Dotted lines mark untreated state boundaries. (E, F) Class occupancy over 48 h, grouped by initial phase. Strip height gives each group’s fraction of starting cells; band width gives its fraction in each class. Dotted line, 24 h. Low-RB-phosphorylation cells are subdivided by simulated history, which the markers cannot distinguish. A dash in the key indicates a class absent from the model. pRB, RB phosphorylation; pHH3+, pHH3-positive.

**S3 Fig.**
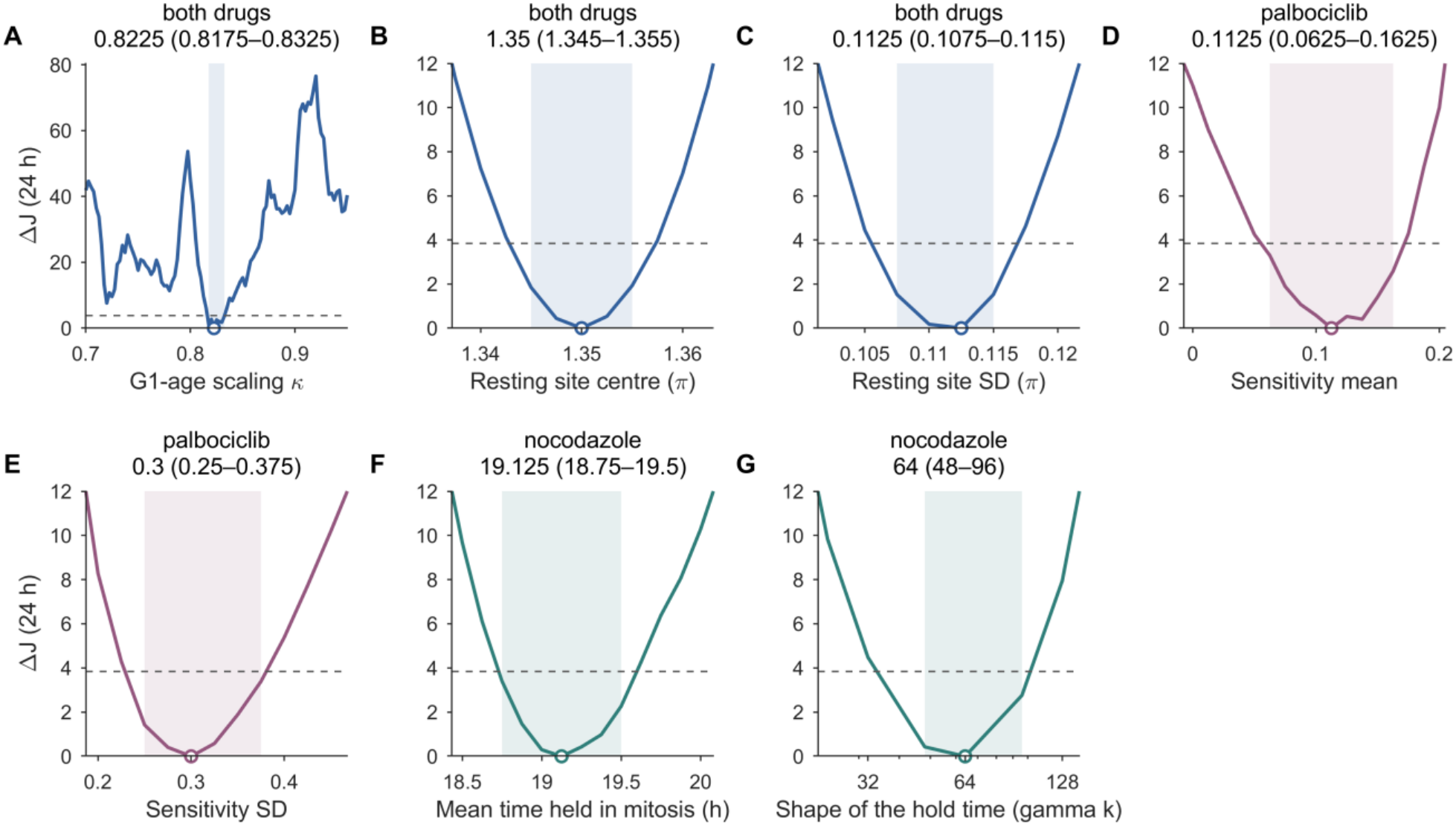
Parameter estimates and profile likelihoods. Increase in objective ΔJ as each parameter is fixed and the remaining free parameters are optimized: (A) G1-age scaling κ; (B, C) resting-site centre and standard deviation; (D, E) palbociclib sensitivity mean and standard deviation; (F, G) nocodazole mean hold time and gamma shape. Panels B–G keep κ fixed at its estimate. Above each panel, estimate (profile interval), where dashed line corresponds to 3.84; shading, profile interval; open circle, estimate. Panel A spans the whole κ grid; in panels B–G, each horizontal axis spans the parameter values around the estimate with ΔJ ≤ 12.

**S4 Fig.**
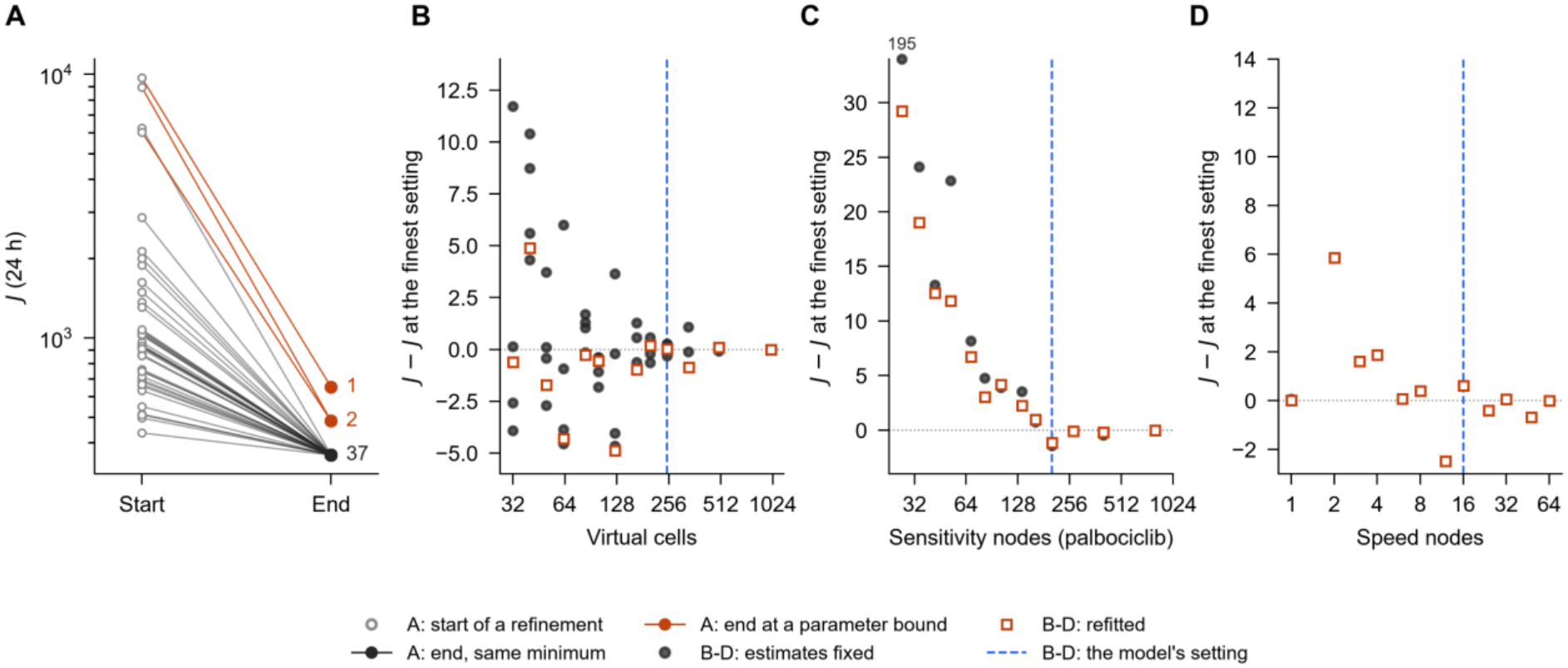
Numerical checks. (A) Objective at the start and end of each of 40 continuous refinements: 37 reached the same minimum, within one grid step of the grid estimates; orange, the three that ended at a parameter bound. (B–D) Objective versus the number of virtual cells, palbociclib sensitivity nodes, or speed nodes, varied individually and expressed relative to the finest setting: filled symbols, fixed parameter estimates; open symbols, refitted parameters; values above the axis are written at its top. The dashed vertical line corresponds to the final-model setting. Above this setting, the objective changed by at most 1.95 and the refitted estimates by at most one grid step.

**S5 Fig.**
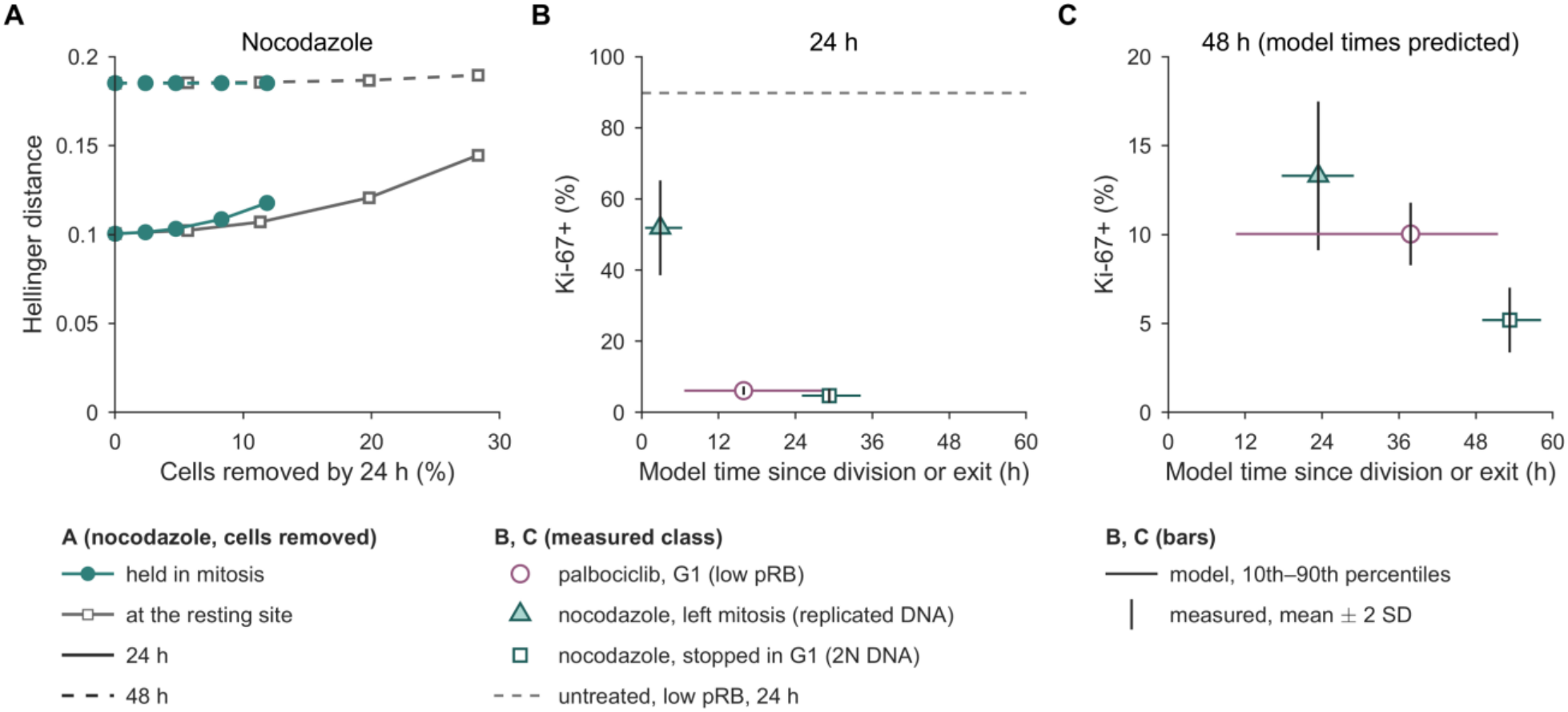
Selective loss of nocodazole-treated cells and Ki-67 consistency. (A) Hellinger distance between the model and the pooled measured distribution at 24 h (fitted; solid lines) and 48 h (predicted; dashed lines) against the percentage of nocodazole-treated cells removed by 24 h, when cells held in mitosis or cells at the resting site survive with probability *v* over 24 h (*v²* over 48 h; points, *v* = 1, 0.9, 0.8, 0.65 and 0.5). (B, C) Measured Ki-67-positive fraction against model time since division or mitotic exit at 24 h (B) and 48 h (C) for palbociclib-treated cells with low pRB and for nocodazole-treated cells that left mitosis (replicated DNA, low pRB) or stopped in G1 (2N DNA, low pRB); horizontal bars, 10th–90th percentiles of model time; vertical bars, mean ± 2 SD of three replicates; dashed line, untreated cells with low pRB at 24 h. Model times at 48 h are predictions; Ki-67 fractions were not fitted. pRB, RB phosphorylation.

**S6 Fig.**
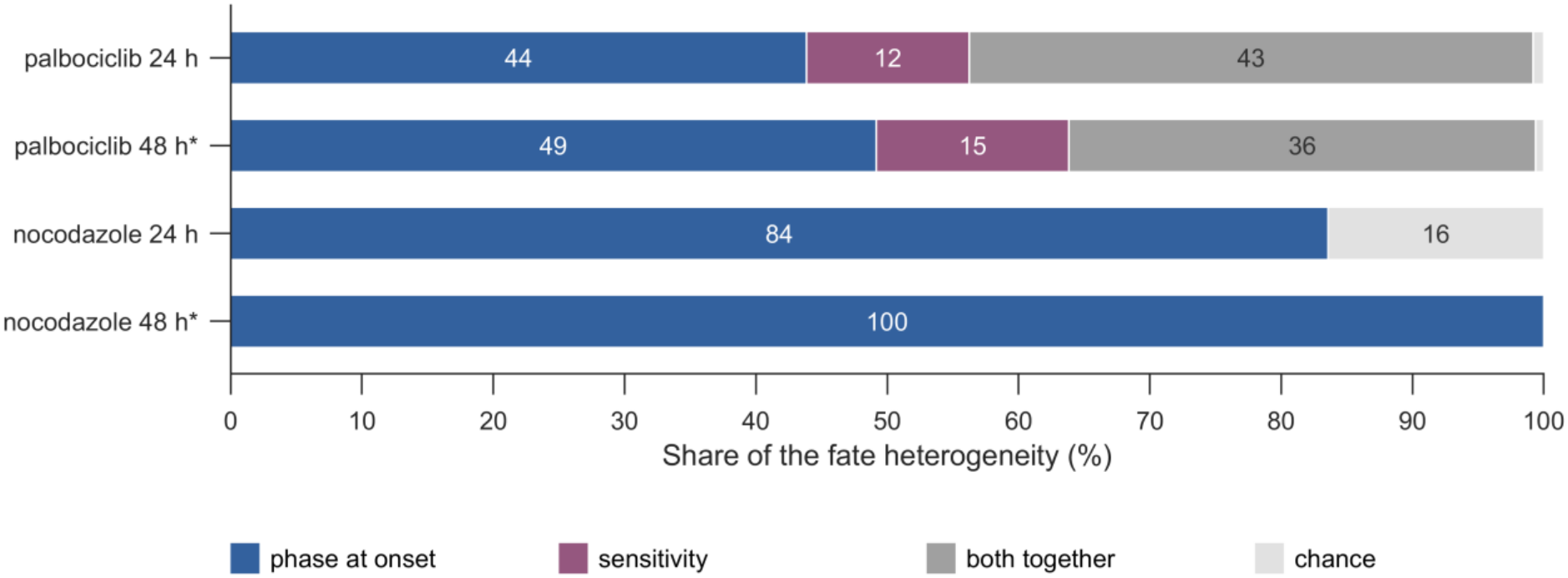
Sources of fate heterogeneity. Contributions of initial phase, sensitivity, their interaction, and the residual component to fate heterogeneity; asterisk, 48 h prediction.

**S7 Fig.**
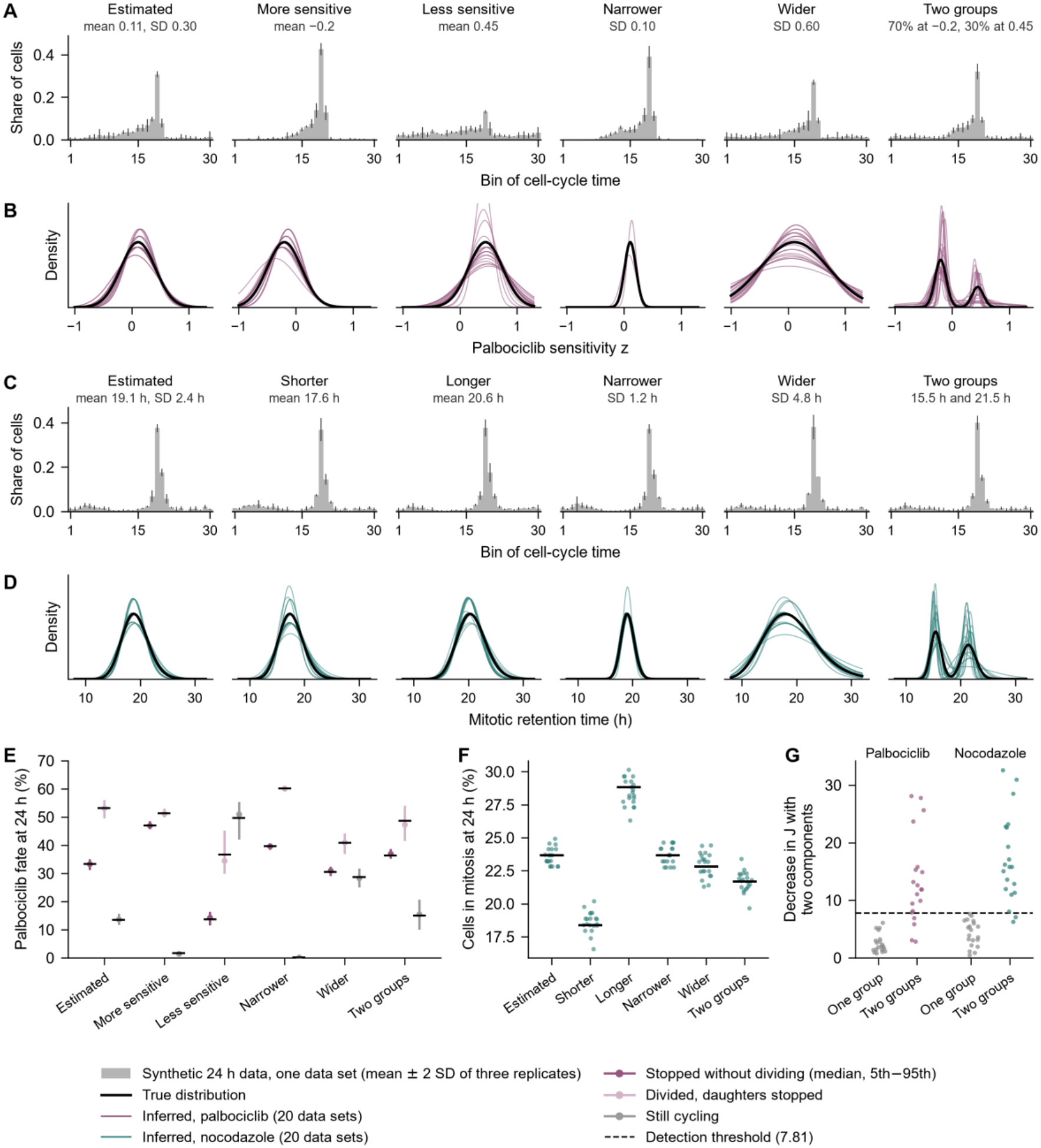
Recovery of known distributions from synthetic data. (A, C) Synthetic 24 h data that enter the fit, for palbociclib (A) and nocodazole (C): one of the 20 data sets (bars, mean of three replicates; lines, ± 2 SD). (B, D) Palbociclib sensitivity (B) and nocodazole retention time (D): true distribution (black) and distributions inferred from the 20 data sets (colour); two groups were fitted with two components. (E) Palbociclib fates and (F) nocodazole-treated cells in mitosis at 24 h, predicted from the fits (median and 5th–95th percentiles in E; one point per data set in F) and from the true distributions (black lines). (G) Decrease in *J* when a second component is allowed, for data from the estimates (one group) or with two groups; dashed line, nominal detection threshold of 7.81.

## References

1. Spencer SL, Gaudet S, Albeck JG, Burke JM, Sorger PK. Non-genetic origins of cell-to-cell variability in TRAIL-induced apoptosis. Nature. 2009;459: 428–432. doi: 10.1038/nature08012

2. Balaban NQ, Merrin J, Chait R, Kowalik L, Leibler S. Bacterial persistence as a phenotypic switch. Science. 2004;305: 1622–1625. doi: 10.1126/science.1099390

3. Buchholz VR, Flossdorf M, Hensel I, Kretschmer L, Weissbrich B, Gräf P, et al. Disparate individual fates compose robust CD8+ T cell immunity. Science. 2013;340: 630–635. doi: 10.1126/science.1235454

4. Russell AB, Trapnell C, Bloom JD. Extreme heterogeneity of influenza virus infection in single cells. eLife. 2018;7: e32303. doi: 10.7554/eLife.32303

5. Hasenauer J, Waldherr S, Doszczak M, Radde N, Scheurich P, Allgöwer F. Identification of models of heterogeneous cell populations from population snapshot data. BMC Bioinformatics. 2011;12: 125. doi: 10.1186/1471-2105-12-125

6. Hasenauer J, Hasenauer C, Hucho T, Theis FJ. ODE constrained mixture modelling: a method for unraveling subpopulation structures and dynamics. PLoS Comput Biol. 2014;10: e1003686. doi: 10.1371/journal.pcbi.1003686

7. Loos C, Moeller K, Fröhlich F, Hucho T, Hasenauer J. A hierarchical, data-driven approach to modeling single-cell populations predicts latent causes of cell-to-cell variability. Cell Syst. 2018;6: 593–603.e13. doi: 10.1016/j.cels.2018.04.008

8. Karlsson M, Janzén DLI, Durrieu L, Colman-Lerner A, Kjellsson MC, Cedersund G. Nonlinear mixed-effects modelling for single cell estimation: when, why, and how to use it. BMC Syst Biol. 2015;9: 52. doi: 10.1186/s12918-015-0203-x

9. Dixit PD, Lyashenko E, Niepel M, Vitkup D. Maximum entropy framework for predictive inference of cell population heterogeneity and responses in signaling networks. Cell Syst. 2020;10: 204–212.e8. doi: 10.1016/j.cels.2019.11.010

10. Fischer DS, Fiedler AK, Kernfeld EM, Genga RMJ, Bastidas-Ponce A, Bakhti M, et al. Inferring population dynamics from single-cell RNA-sequencing time series data. Nat Biotechnol. 2019;37: 461–468. doi: 10.1038/s41587-019-0088-0

11. Schiebinger G, Shu J, Tabaka M, Cleary B, Subramanian V, Solomon A, et al. Optimal-transport analysis of single-cell gene expression identifies developmental trajectories in reprogramming. Cell. 2019;176: 928–943.e22. doi: 10.1016/j.cell.2019.01.006

12. Basse B, Ubezio P. A generalised age-and phase-structured model of human tumour cell populations both unperturbed and exposed to a range of cancer therapies. Bull Math Biol. 2007;69: 1673–1690. doi: 10.1007/s11538-006-9185-6

13. Hross S, Hasenauer J. Analysis of CFSE time-series data using division-, age-and label-structured population models. Bioinformatics. 2016;32: 2321–2329. doi: 10.1093/bioinformatics/btw131

14. Falcetta F, Lupi M, Colombo V, Ubezio P. Dynamic rendering of the heterogeneous cell response to anticancer treatments. PLoS Comput Biol. 2013;9: e1003293. doi: 10.1371/journal.pcbi.1003293

15. Gross SM, Mohammadi F, Sanchez-Aguila C, Zhan PJ, Liby TA, Dane MA, et al. Analysis and modeling of cancer drug responses using cell cycle phase-specific rate effects. Nat Commun. 2023;14: 3450. doi: 10.1038/s41467-023-39122-z

16. Mutsuddy A, Huggins JR, Amrit AK, Harley-Gasaway AM, Erdem C, Jones ET, et al. Mechanistic modeling of cell viability assays with in silico lineage tracing. PLoS Comput Biol. 2025;21: e1013156. doi: 10.1371/journal.pcbi.1013156

17. Kafri R, Levy J, Ginzberg MB, Oh S, Lahav G, Kirschner MW. Dynamics extracted from fixed cells reveal feedback linking cell growth to cell cycle. Nature. 2013;494: 480–483. doi: 10.1038/nature11897

18. Kuritz K, Stöhr D, Pollak N, Allgöwer F. On the relationship between cell cycle analysis with ergodic principles and age-structured cell population models. J Theor Biol. 2017;414: 91–102. doi: 10.1016/j.jtbi.2016.11.024

19. Thomas P. Making sense of snapshot data: ergodic principle for clonal cell populations. J R Soc Interface. 2017;14: 20170467. doi: 10.1098/rsif.2017.0467

20. Niepel M, Spencer SL, Sorger PK. Non-genetic cell-to-cell variability and the consequences for pharmacology. Curr Opin Chem Biol. 2009;13: 556–561. doi: 10.1016/j.cbpa.2009.09.015

21. Zikry TM, Wolff SC, Ranek JS, Davis HM, Naugle A, Luthra N, et al. Cell cycle plasticity underlies fractional resistance to palbociclib in ER+/HER2− breast tumor cells. Proc Natl Acad Sci U S A. 2024;121: e2309261121. doi: 10.1073/pnas.2309261121

22. Gaglia G, Kabraji S, Rammos D, Dai Y, Verma A, Wang S, et al. Temporal and spatial topography of cell proliferation in cancer. Nat Cell Biol. 2022;24: 316–326. doi: 10.1038/s41556-022-00860-9

23. Stallaert W, Kedziora KM, Taylor CD, Zikry TM, Ranek JS, Sobon HK, et al. The structure of the human cell cycle. Cell Syst. 2022;13: 230–240.e3. doi: 10.1016/j.cels.2021.10.007

24. Stallaert W, Taylor SR, Kedziora KM, Taylor CD, Sobon HK, Young CL, et al. The molecular architecture of cell cycle arrest. Mol Syst Biol. 2022;18: e11087. doi: 10.15252/msb.202211087

25. Gut G, Tadmor MD, Pe’er D, Pelkmans L, Liberali P. Trajectories of cell-cycle progression from fixed cell populations. Nat Methods. 2015;12: 951–954. doi: 10.1038/nmeth.3545

26. Ye Y, Gao L, Zhang S. Circular trajectory reconstruction uncovers cell-cycle progression and regulatory dynamics from single-cell Hi-C maps. Adv Sci (Weinh). 2019;6: 1900986. doi: 10.1002/advs.201900986

27. Zheng SC, Stein-O’Brien G, Augustin JJ, Slosberg J, Carosso GA, Winer B, et al. Universal prediction of cell-cycle position using transfer learning. Genome Biol. 2022;23: 41. doi: 10.1186/s13059-021-02581-y

28. Novák B, Tyson JJ. A model for restriction point control of the mammalian cell cycle. J Theor Biol. 2004;230: 563–579. doi: 10.1016/j.jtbi.2004.04.039

29. Gérard C, Goldbeter A. Temporal self-organization of the cyclin/Cdk network driving the mammalian cell cycle. Proc Natl Acad Sci U S A. 2009;106: 21643–21648. doi: 10.1073/pnas.0903827106

30. Ferrell JE, Tsai TYC, Yang Q. Modeling the cell cycle: why do certain circuits oscillate? Cell. 2011;144: 874–885. doi: 10.1016/j.cell.2011.03.006

31. Tyson JJ, Novák B. Models in biology: lessons from modeling regulation of the eukaryotic cell cycle. BMC Biol. 2015;13: 46. doi: 10.1186/s12915-015-0158-9

32. Weis MC, Avva J, Jacobberger JW, Sreenath SN. A data-driven, mathematical model of mammalian cell cycle regulation. PLoS One. 2014;9: e97130. doi: 10.1371/journal.pone.0097130

33. Lang PF, Penas DR, Banga JR, Weindl D, Novak B. Reusable rule-based cell cycle model explains compartment-resolved dynamics of 16 observables in RPE-1 cells. PLoS Comput Biol. 2024;20: e1011151. doi: 10.1371/journal.pcbi.1011151

34. Cortés-Ríos J, Rodriguez-Fernandez M, Sorger PK, Fröhlich F. Dynamic modelling of cell cycle arrest through integrated single-cell and mathematical modelling approaches. PLoS Comput Biol. 2025;21: e1012890. doi: 10.1371/journal.pcbi.1012890

35. Darzynkiewicz Z, Bruno S, Del Bino G, Gorczyca W, Hotz MA, Lassota P, et al. Features of apoptotic cells measured by flow cytometry. Cytometry. 1992;13: 795–808. doi: 10.1002/cyto.990130802

36. Miller I, Min M, Yang C, Tian C, Gookin S, Carter D, et al. Ki67 is a graded rather than a binary marker of proliferation versus quiescence. Cell Rep. 2018;24: 1105–1112.e5. doi: 10.1016/j.celrep.2018.06.110

37. Rieder CL, Maiato H. Stuck in division or passing through: what happens when cells cannot satisfy the spindle assembly checkpoint. Dev Cell. 2004;7: 637–651. doi: 10.1016/j.devcel.2004.09.002

38. Gascoigne KE, Taylor SS. Cancer cells display profound intra-and interline variation following prolonged exposure to antimitotic drugs. Cancer Cell. 2008;14: 111–122. doi: 10.1016/j.ccr.2008.07.002

39. Raue A, Kreutz C, Maiwald T, Bachmann J, Schilling M, Klingmüller U, et al. Structural and practical identifiability analysis of partially observed dynamical models by exploiting the profile likelihood. Bioinformatics. 2009;25: 1923–1929. doi: 10.1093/bioinformatics/btp358

40. Kreutz C, Raue A, Timmer J. Likelihood based observability analysis and confidence intervals for predictions of dynamic models. BMC Syst Biol. 2012;6: 120. doi: 10.1186/1752-0509-6-120

41. Fry DW, Harvey PJ, Keller PR, Elliott WL, Meade M, Trachet E, et al. Specific inhibition of cyclin-dependent kinase 4/6 by PD 0332991 and associated antitumor activity in human tumor xenografts. Mol Cancer Ther. 2004;3: 1427–1438. doi: 10.1158/1535-7163.1427.3.11

42. Chung M, Liu C, Yang HW, Köberlin MS, Cappell SD, Meyer T. Transient hysteresis in CDK4/6 activity underlies passage of the restriction point in G1. Mol Cell. 2019;76: 562–573.e4. doi: 10.1016/j.molcel.2019.08.020

43. Asghar US, Barr AR, Cutts R, Beaney M, Babina I, Sampath D, et al. Single-cell dynamics determines response to CDK4/6 inhibition in triple-negative breast cancer. Clin Cancer Res. 2017;23: 5561–5572. doi: 10.1158/1078-0432.CCR-17-0369

44. Roberts PJ, Kumarasamy V, Witkiewicz AK, Knudsen ES. Chemotherapy and CDK4/6 inhibitors: unexpected bedfellows. Mol Cancer Ther. 2020;19: 1575–1588. doi: 10.1158/1535-7163.MCT-18-1161

45. Gatenby RA, Silva AS, Gillies RJ, Frieden BR. Adaptive therapy. Cancer Res. 2009;69: 4894– 4903. doi: 10.1158/0008-5472.CAN-08-3658

46. West J, You L, Zhang J, Gatenby RA, Brown JS, Newton PK, et al. Towards multidrug adaptive therapy. Cancer Res. 2020;80: 1578–1589. doi: 10.1158/0008-5472.CAN-19-2669

47. Blajeski AL, Phan VA, Kottke TJ, Kaufmann SH. G1 and G2 cell-cycle arrest following microtubule depolymerization in human breast cancer cells. J Clin Invest. 2002;110: 91–99. doi: 10.1172/JCI13275

48. Brito DA, Rieder CL. Mitotic checkpoint slippage in humans occurs via cyclin B destruction in the presence of an active checkpoint. Curr Biol. 2006;16: 1194–1200. doi: 10.1016/j.cub.2006.04.043

49. Andreassen PR, Lohez OD, Lacroix FB, Margolis RL. Tetraploid state induces p53-dependent arrest of nontransformed mammalian cells in G1. Mol Biol Cell. 2001;12: 1315–1328. doi: 10.1091/mbc.12.5.1315

50. Uetake Y, Sluder G. Cell cycle progression after cleavage failure: mammalian somatic cells do not possess a “tetraploidy checkpoint”. J Cell Biol. 2004;165: 609–615. doi: 10.1083/jcb.200403014

51. Meitinger F, Belal H, Davis RL, Martinez MB, Shiau AK, Oegema K, et al. Control of cell proliferation by memories of mitosis. Science. 2024;383: 1441–1448. doi: 10.1126/science.add9528

52. Spencer SL, Cappell SD, Tsai FC, Overton KW, Wang CL, Meyer T. The proliferation-quiescence decision is controlled by a bifurcation in CDK2 activity at mitotic exit. Cell. 2013;155: 369–383. doi: 10.1016/j.cell.2013.08.062

53. Gookin S, Min M, Phadke H, Chung M, Moser J, Miller I, et al. A map of protein dynamics during cell-cycle progression and cell-cycle exit. PLoS Biol. 2017;15: e2003268. doi: 10.1371/journal.pbio.2003268

54. Lambert B, Gavaghan DJ, Tavener SJ. A Monte Carlo method to estimate cell population heterogeneity from cell snapshot data. J Theor Biol. 2021;511: 110541. doi: 10.1016/j.jtbi.2020.110541

55. Augustin D, Lambert B, Wang K, Walz AC, Robinson M, Gavaghan D. Filter inference: a scalable nonlinear mixed effects inference approach for snapshot time series data. PLoS Comput Biol. 2023;19: e1011135. doi: 10.1371/journal.pcbi.1011135

56. Cornwell JA, Crncec A, Afifi MM, Tang K, Amin R, Cappell SD. Loss of CDK4/6 activity in S/G2 phase leads to cell cycle reversal. Nature. 2023;619: 363–370. doi: 10.1038/s41586-023-06274-3

57. Sharma SV, Lee DY, Li B, Quinlan MP, Takahashi F, Maheswaran S, et al. A chromatin-mediated reversible drug-tolerant state in cancer cell subpopulations. Cell. 2010;141: 69–80. doi: 10.1016/j.cell.2010.02.027

58. Shaffer SM, Dunagin MC, Torborg SR, Torre EA, Emert B, Krepler C, et al. Rare cell variability and drug-induced reprogramming as a mode of cancer drug resistance. Nature. 2017;546: 431–435. doi: 10.1038/nature22794

59. Pratt V. Direct least-squares fitting of algebraic surfaces. SIGGRAPH Comput Graph. 1987;21: 145–152. doi: 10.1145/37402.37420

60. Hendzel MJ, Wei Y, Mancini MA, Van Hooser A, Ranalli T, Brinkley BR, et al. Mitosis-specific phosphorylation of histone H3 initiates primarily within pericentromeric heterochromatin during G2 and spreads in an ordered fashion coincident with mitotic chromosome condensation. Chromosoma. 1997;106: 348–360. doi: 10.1007/s004120050256

61. Araujo AR, Gelens L, Sheriff RSM, Santos SDM. Positive feedback keeps duration of mitosis temporally insulated from upstream cell-cycle events. Mol Cell. 2016;64: 362–375. doi: 10.1016/j.molcel.2016.09.018

62. Powell EO. Growth rate and generation time of bacteria, with special reference to continuous culture. J Gen Microbiol. 1956;15: 492–511. doi: 10.1099/00221287-15-3-492

63. Buchkovich K, Duffy LA, Harlow E. The retinoblastoma protein is phosphorylated during specific phases of the cell cycle. Cell. 1989;58: 1097–1105. doi: 10.1016/0092-8674(89)90508-4

64. Roukos V, Pegoraro G, Voss TC, Misteli T. Cell cycle staging of individual cells by fluorescence microscopy. Nat Protoc. 2015;10: 334–348. doi: 10.1038/nprot.2015.016

65. Bellman R, Harris TE. On the theory of age-dependent stochastic branching processes. Proc Natl Acad Sci U S A. 1948;34: 601–604. doi: 10.1073/pnas.34.12.601

66. Gibbs AL, Su FE. On choosing and bounding probability metrics. Int Stat Rev. 2002;70: 419–435. doi: 10.1111/j.1751-5823.2002.tb00178.x

67. Raue A, Steiert B, Schelker M, Kreutz C, Maiwald T, Hass H, et al. Data2Dynamics: a modeling environment tailored to parameter estimation in dynamical systems. Bioinformatics. 2015;31: 3558–3560. doi: 10.1093/bioinformatics/btv405

68. Breiman L, Friedman JH, Olshen RA, Stone CJ. Classification and regression trees. Belmont (CA): Wadsworth International Group; 1984.

